# Proxies for visual performance predict repeatable individual differences in exploratory but not social behaviours

**DOI:** 10.64898/2026.12.22.775818

**Authors:** N.M Hamilton, K Dunkley, M. J How, C Drerup, S.R Matchette, J.E Herbert-Read

**Affiliations:** Department of Zoology, University of Cambridge, Cambridge, CB2 3EJ, UK; Lancaster Environment Centre, Lancaster University, Lancaster, LA1 4YQ, UK; Christ’s College, University of Cambridge, Cambridge, CB2 3BU, UK; Department of Biology, University of Oxford, OX1 3EL, Oxford, UK; School of Biological Sciences, University of Bristol, Bristol, UK; Magdalen College, University of Oxford, Oxford, OX1 4AU, UK; Aquatic Ecology Unit, Department of Biology, Lund University, Lund, Sweden

## Abstract

The ability of animals to extract information from their environment is likely to differ between individuals within populations. In turn, differences in perceptual performance may shape repeatable differences in individuals’ behaviour, such as their tendencies to explore novel environments or interact with others. Measuring if individual differences in visual performance are related to differences in behaviour, therefore, allows us to explore the mechanisms shaping intraspecific behavioural variation. Here we investigate relationships between intraspecific variation in visual performance and the behaviour of three-spined sticklebacks (*Gasterosteus aculeatus*). Using optomotor tests, we first detected consistent differences in individuals’ responses to visual stimuli (optic flow and contrast), suggesting that individuals differ in their visual performance. Individuals that scored higher in proxies for visual performance were more exploratory in a novel environment, increasing their speed and spending less time stationary, compared to individuals which scored lower in their visual performance. However, there was no relationship between individuals’ visual performance and their sociability, measured by their tendency to shoal with others. These results identify a link between the visual performance of individuals and repeatable differences in their exploratory behaviour. We discuss these findings in relation to the interdependencies between visual performance and behavioural actions.

## INTRODUCTION

Consistent inter-individual variation in the behavioural tendencies of individuals within species has been widely documented (Dall et al, 2004; Bell, 2007; Ioannou & Dall, 2016; Jolles et al, 2017), with repeatable aspects of individuals’ behaviours including, but not limited to, exploratory behaviour (King et al, 2013), boldness/shyness (Ward et al, 2004; Way et al, 2016), social tendencies (Bergmüller et al, 2010), and aggression (Magnhagen & Bunnefeld, 2009; Way et al, 2016). Theoretical models have attempted to explain the existence of variation in the behaviour of individuals within populations, with life history trade-offs predicted to explain the existence of adaptive variation within populations (Wolf et al, 2007). At a mechanistic level, differences in individual behaviour may be explained by morphological or physiological differences between individuals. For example, as body size increases and predation risk decreases, individuals may increase their exploratory tendencies to exploit more of their environment at lower risk (Brown et al, 2007; Harris et al, 2010; Healy et al, 2013). Similarly, individuals with higher metabolic rates may require increased energetic resources (Millidine et al, 2010), leading them to be more risk prone and explore more of their environment (Rands et al, 2003; Careau et al, 2008; Luttbeg & Sih, 2010; Wolf & Weissing, 2010; but see Houston, 2010). Differences in the ability of individuals to extract information from their environment could also promote individual differences in behaviour. For example, individuals with high-performing sensory systems may be bolder due to improved detection of resources or risks (Harcourt et al, 2010), or may increase exploratory behaviour to gather resources needed to offset the increased costs associated with maintaining or repairing sensory machinery (Niven & Laughlin, 2008; Cox et al, 2010). On the other hand, such individuals might be less exploratory, as they may be more aware of the presence of risk in their surrounding environment (Stankowich & Blumstein, 2005). In either case, a relationship is expected between an individuals’ perceptual performance and their exploratory behaviour.

An individual’s ability to detect information in its environment may also be linked to their social tendencies. First, individuals with lower abilities to detect risks may be more likely to associate with conspecifics, as they may rely more on grouping as a defensive strategy (Krause & Ruxton, 2002; Lehtonen & Jaatinen, 2016). Conversely, individuals with improved abilities to privately gather information may be less likely to associate with conspecifics to reduce competition costs associated with group living (see Ward et al, 2006, for a review; van Havre & Fitzgerald, 1988; Krause, 1999). An individuals’ perceptual performance may also be linked to their reliance on social information. For example, some individuals may be less reliant on social information if they are effective at detecting information privately (Vickery et al, 1991). Instead, others may be more reliant on copying the decisions of conspecifics, thereby gaining access to resources without having initially detected those resources themselves (Giraldeau & Beauchamp. 1999; Kurvers et al, 2009). While such ‘producer-scrounger’ dynamics are well documented (Vickery et al, 1991; Beauchamp & Giraldeau, 1997; Barta & Giraldeau, 1998; Katnelson et al, 2008; King et al, 2009), whether there is a link between an individual’s ability to detect information and their reliance on social cues remains to be tested.

Many animals rely on vision for behavioural tasks, with key aspects of visual performance including, but not limited to, contrast sensitivity (Histed et al, 2012; Pelli & Bex, 2013; O’Carroll & Wiederman, 2014; Olsson et al, 2018) spatial acuity (see Caves et al, 2018, for a review; Groegner et al, 2005; Baldwin & Johnsen, 2011) and temporal acuity (Borst & Egelhaaf, 1989). Contrast sensitivity is facilitated by comparisons between photoreceptor responses across the retina (O’Carroll & Wiederman, 2014), and improved contrast sensitivity facilitates more accurate object detection and feature discrimination (Cumming & DeAngelis, 2001; Olsson et al, 2018). Spatial acuity describes the ability of an animal to detect detail within a scene (Groegner et al, 2005; Baldwin & Johnsen, 2011; Caves et al, 2018: Caves et al, 2020), with more spatially acute vision allowing objects to be resolved at a greater distance or at finer-scale. Visual systems can also vary in their temporal acuity, the ability to resolve changes in a visual scene over time (Brown, 1972; Warrant, 1999; Stöckl, O’Carroll & Warrant, 2016), with higher temporal resolution enabling accurate motion detection at high speeds (Billino, Bremmer & Gegenfurtner, 2008). These key aspects of visual performance vary between species (Land & Nilsson, 2012), but also within species, with this variation driven by a number of factors, including differences in eye or body size (Kiltie, 2001; Tappeiner et al, 2012; Caves et al, 2017; Corral-Lopez et al, 2017), age (Ishigaki & Miyao, 1994; Groegner et al, 2005; Baldwin & Johnsen, 2011) or disease (Lin et al, 2008). Contrast sensitivity and spatiotemporal acuity are important features underpinning motion vision in animals, particularly with reference to the detection of optic flow associated with ego-centric motion (O’Caroll & Wiederman, 2014) and can therefore be quantified non-invasively (Caves, Busserolles, & Kelley, 2021). These aspects of visual performance can be measured invasively using optokinetic tests (Carvalho et al, 2002; Mueller & Neuhauss, 2010; Caves et al, 2020) and non-invasively using optomotor tests (Douglas & Hawryshyn, 1990). Reponses to optomotor tests may act as a proxy for visual performance and allow us to determine relationships between visual performance and behaviour.

Here we test whether proxies for visual performance predict repeatable individual differences in exploratory and social behaviour in three-spined sticklebacks (*Gasterosteus aculeatus,* Linneaus, 1758). Sticklebacks are a perciform teleost species found in marine, fresh, and brackish waters, predominantly in temperate regions of the northern hemisphere. These fish are found in social groups throughout many life stages. Sticklebacks are highly visual predators that live in visually complex environments, predominantly utilising visual mechanisms when hunting for prey (Norton & Gutiérrez, 2019). Sticklebacks show strong and consistent interindividual variation in their behaviour within populations (Bell, 2005). For example, behaviours such as exploration, activity, and sociability have been found to be repeatable between individuals over time (Huntingford, 1976; Dingemanse et al, 2007). The reliance of sticklebacks on visual information and the evidence of their repeatable behavioural variation makes this species an ideal model system to investigate relationships between individual differences in proxies for visual performance and behaviour.

## METHODS

### Animal husbandry

Three-spined sticklebacks (n = 84, mean ± S.E. standard length = 44.44 ± 0.68 mm, min length = 29.4 mm, max length = 61.0 mm) were collected from streams connected to the River Cam in Cambridge, UK, during December 2020 (procedures approved by the University of Cambridge IACUC protocol number Z0080/20). Fish were kept in a temperature-controlled room (∼ 10.5 °C) in communal tanks and exposed to a 12:12hr (L:D) diurnal cycle (07:00 - 19:00) and were in non-reproductive condition. Water circulation was maintained using an AllPond solutions 1000L/H Aquarium external filter (model 1000EF) and aerated. The housing tanks underwent a 20% water change weekly with aged and conditioned tap water (API® Stress Coat water conditioner). Tanks contained a gravel substrate, and artificial and real plants for shelter and enrichment. Sticklebacks inside the housing tanks were fed three frozen cubes (12.5 g) of bloodworm (Superfish®) daily between 15:00 - 18:00 following trials. Fish that had been used in experimental trials were housed separately to those that had not been involved.

For each fish, we quantified how individuals performed in contrast sensitivity and temporal acuity visual assays, and separately their explorative tendencies and sociability (see electronic supplementary Figure S1A for study design; n = 912 trials in total). During this experimental phase, batches of 12 individual sticklebacks were transported from the housing tanks and were placed into 12 individual holding tanks. Individual holding tanks comprised of fine mesh and measured 15 x 20 x 10 cm (length x width x height), allowing olfactory and visual cues between tanks, while allowing identities of individuals to be maintained. Each individual holding tank contained an artificial plant for shelter and enrichment and all tanks were positioned within the edge of a larger square tank (100 x 100 x 15 cm: length x width x height). The water within the larger tank was temperature controlled to 13.4 °C (mean, range: 13.1 - 13.7 °C) using a D-D DC-300 series refrigerant cooler. Water circulation was maintained using an AllPond solutions 1000L/H Aquarium external filter (model 1000EF). The water inside the larger tank was kept at a depth of 9 cm and aerated using a NICREW 1.7W air pump. Fish in holding tanks were fed ∼ five defrosted blood worms each (Superfish frozen blood worm) between 15:00 - 18:00 and post trials. The light in the experimental room operated on a 12-hr dark light diurnal cycle (06:00 - 18:00), and after each day of experiments, the tanks were exposed to the light cycle within the experimental room.

Experiments on a single batch of fish took 10 days to complete with each fish completing one experiment per day (see electronic supplementary material Figure S1A). After the fifth day of trials, 10 litres of preconditioned, aerated, and aged water were changed with water from the large square tank. After the 10 days of trials, 30 litres of new water were changed with water from the large square tank, and all individual holding tanks were removed and cleaned using fresh conditioned water. A new batch of 12 fish were then divided into the individual holding tanks and the experiments continued. In total, 84 fish were tested, although three individuals did not complete all 10 days’ worth of trials and therefore these fish were removed from the analysis. Following trials, all individuals were photographed, and body lengths calculated from images by taking the distance from their snout to the base of the caudal tail and standardising these lengths using a known length within the images using a bespoke script in MATLAB (The Mathworks Inc; Natick, MA, USA).

### Experimental set-up

The proxies for visual performance, exploration and sociability assays were all completed within the same experimental set-up (Figure 1B, C&D) surrounded by a black felt screen to visually isolate the set-up from the rest of the room. The set-up consisted of a projector (ELEPHAS Projector Q9 Native 1080P HD) and camera (Nikon D7000) which were positioned centrally 263 cm and 257 cm respectively above a circular experimental arena (80 x 29 cm; diameter x height). The circular experimental arena was placed centrally inside a larger square tank (100 x 100 x 15 cm; length x width x height) where the individual holding tanks were also kept. A white circular drum (35.5 cm diameter) was placed centrally within the circular experimental arena to create an annulus arena, with a 22.25 cm wide channel for the fish to swim around (Figure 1B). The water level inside the experimental arena was kept at 10 cm depth and aerated overnight using a NICREW 1.7W air pump. The aerator was removed during experiments to prevent water surface distortion when recording trials. Every morning before experiments began, 10 litres of water were exchanged between the larger square tank and the experimental arena. All trials within the experimental set-up were recorded using the Nikon camera control pro application (Nikon Inc.) connected to a laptop (MacBook Pro). Trials were filmed in 1920 x 1080 pixels and 24 fps. Different virtual backgrounds (see below) were projected into the experimental arena from a Dell G15 5510 gaming laptop. A visual barrier was positioned to ensure that the projections did not project into any of the holding tanks.

**Figure 1:**
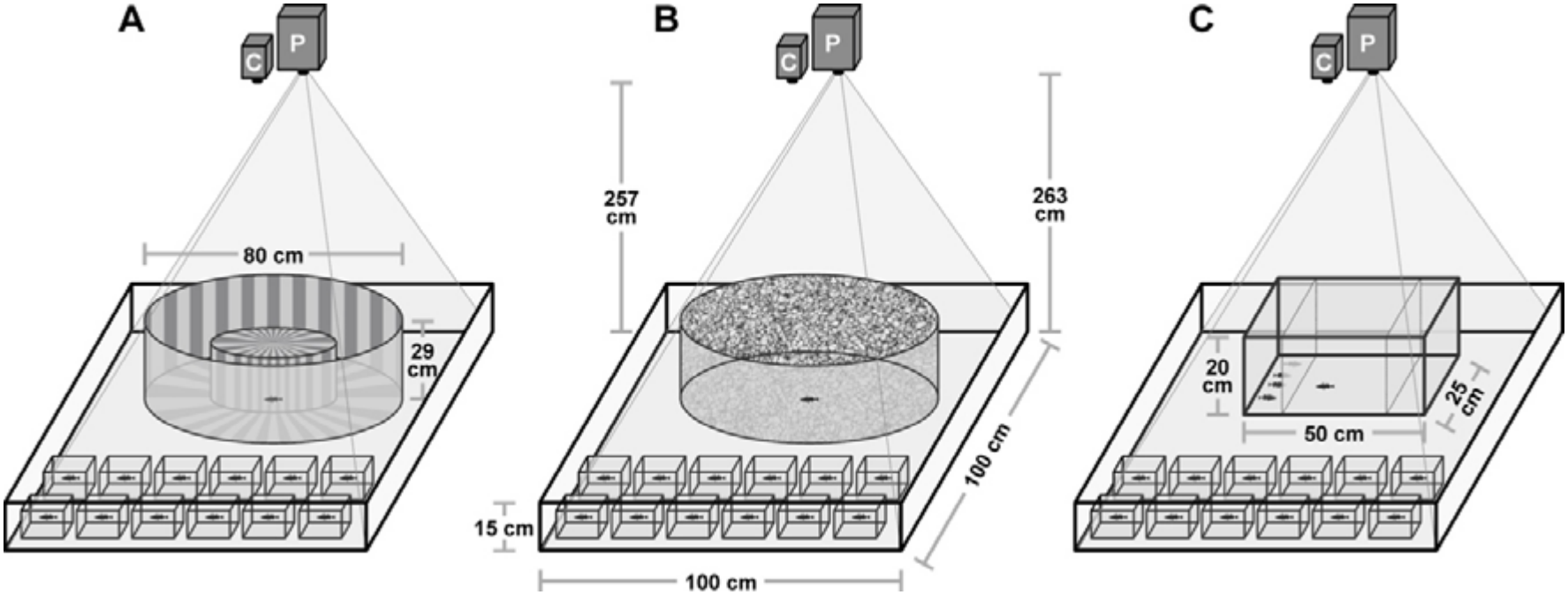
Schematics of the experimental set-ups where fish were individually held and where all assays were completed: (A) visual performance assays, (B) exploration assay, and (C) the sociability assay. Video camera/projector placed directly above arenas for all experiments.

The daily testing phase occurred between the hours of 07:00 - 17:00. Trials ran between June to October 2021. The testing order for all fish was randomised each day to eliminate any potential ordering or time of day effects. The fish undertook a total of three contrast sensitivity trials, three temporal acuity trials, two exploration assays and two sociability assays across a 10-day period during the experimental phase (see electronic supplementary material Figure S1A). We performed three contrast sensitivity/temporal acuity assays and two exploration/sociability assays as it was predicted that detecting repeatable differences in visual performance would be more difficult than behaviour. Once a trial was completed, the individual fish was removed from the arena and returned to its individual holding tank. The next trial then began, until all 12 fish had been tested in the day.

### Visual performance assays

We used two optomotor assays to measure proxies for the contrast sensitivity and temporal acuity of an individual’s response to an optic flow pattern. In these tests, the location of individual fish relative to the visual stimuli was not controlled, nor do we attempt to identify the minimal thresholds at which fish respond to either the contrast or acuity patterns (see below). Therefore, the scores for visual performance do not reflect the absolute contrast sensitivity or temporal acuity thresholds of the individual fish but provide a proxy for visual performance relative to the other individuals tested in the apparatus.

### Contrast sensitivity stimuli

All visual stimuli used in this experiment were generated in MATLAB (The Mathworks Inc; Natick, MA, U.S.A.). An image of a wagon wheel was first created with 90 x 4° segments. Ten different wagon wheel images were constructed, where the alternating segments of each wagon wheel had different greyscale intensities. Segments of the wheel either had grayscale (uint8) values of either; 128 v 128, 127 v 129, 126 v 130, 125 v 131, 124 v 132, 123 v 133, 122 v 134, 121 v 135, 120 v 136, or 119 v 137 creating a total of ten different contrast treatment images. The grayscale values chosen for this study were predetermined in pilot studies and allowed us to detect fine scale changes in an individual’s visual performance. Motion pictures of the wagon wheels rotating at 0.3 degrees per frame were then created and saved at 60 frames per second. This created 5-second-long clips of the rotating wagon wheels. Each contrast treatment had a clockwise and anticlockwise rotation clip. The clips were then imported into the software DaVinci Resolve Studio (v.17.2.1) and replicated, to make a one-minute video per contrast treatment and rotation (20 contrast treatment videos in total). These one-minute videos were then ordered to create five 20-minute playbacks. The five playbacks were created using a random block design to ensure no contrast treatment occurred during the same period between playbacks. The one-minute videos alternated between clockwise and anticlockwise throughout the playbacks.

To determine the contrast between the wagon wheel segments of our ten different treatment images when projected into the arena, we measured, for each treatment, the contrast of 10 adjacent segment pairs, with all pairs being equidistantly distributed throughout the arena. Using a spectrometer (Ocean HDX, Ocean Optics, Orlando, USA) coupled to a 600 μm bare optic fibre (P600-10-UV/VIS; Ocean Insight), we mounted the uncoupled end of the optic fibre at a 45 degrees angle approximately 10 cm above each segment, so that its catchment area was restricted to and centralised on the centre of the sampled wagon wheel segment. We then calculated the Michelson contrast (MC; Pelli & Bex, 2013) between adjacent segment pairs based on the segment’s reflectance values (400-700 nm) using the equation

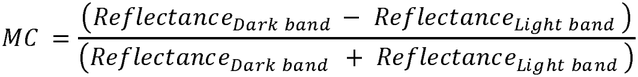

giving a value between 0 and 1, where 0 would indicate no difference in contrast between the bands, and larger values indicating larger differences in contrast between the bands (see supplementary Figure S2A). We calculated an average contrast for each treatment by taking the mean of all Michelson contrasts obtained for one treatment (see supplementary material Figure S3A & B).

### Temporal acuity stimuli

For the temporal acuity playbacks, the same image of a wagon wheel was used as for the contrast sensitivity trials (90 x 4° segments) however, with alternating contrasts of 119 v 137 greyscale intensity. Playbacks of this wagon wheel rotating at different rotational speeds were then produced. Rotational speed varied from 18 degrees per second to 180 degrees per second, in increments of 18 degrees per frame, making ten playback speeds for both a clockwise and anticlockwise direction (20 treatments in total). These short videos were then compiled in Da Vinci Resolve Studio to create five 20-minute playbacks. Pilot studies were used to determine the rotational speeds used in this experiment to ensure some speeds were within an individual’s perceptual range and others marginally outside. Similar to the contrast trials, the speed of the stimuli was randomised during the 20-minute trials using a random block design to ensure no treatment was repeated during the same time period between playbacks. The rotational direction (clockwise or anticlockwise) of the stripes also alternated every minute within the playbacks. In these trials we also intended to investigate spatial acuity by altering the band width of the rotating stimulus to get progressively smaller. However, as bandwidth size decreased, this created an optical illusion when projected into the arena that did not reflect the images created. We therefore chose to manipulate the rotational speed of the bands to investigate temporal resolution and an individual’s response to optic flow.

### Experimental protocol

For both assays, an individual fish was netted from its holding tank and placed inside the annulus arena. All individuals were subject to a 10-minute acclimation period where a grey background was projected into the arena (Figure 1A). Following this, a playback of moving bands varying in either their contrast (for the contrast sensitivity assay) or rotational speed (for the temporal acuity assay) were projected into the same arena. Such stimuli were projected on the side and bottom of the circular arena. Many species of fish, including sticklebacks, swim in the same direction of the rotating bands if the bands are perceived as moving (LeFauve & Connaughton 2017; Matsuo et al, 2021; Mueller & Neuhauss, 2010; Shaw & Tucker, 1965). For the contrast sensitivity assays, one of five playbacks was given to a fish. Each playback contained 10 different contrast treatments (difference in contrast between alternating bands), each lasting one minute, and repeated in both clockwise and anticlockwise direction, totalling 20-minute-long playbacks. The order that each contrast appeared within each playback was balanced, ensuring that no contrast treatment was more likely to occur at the start or end of trials. Like the contrast sensitivity assays trials, the temporal acuity playbacks (five playbacks in total) were 20 minutes long, containing 10 different rotational speeds in both clockwise and anticlockwise directions. The rotational speed of the stimuli was also ordered in a balanced design across playbacks. The contrast trials took place on the first, fifth and ninth day of testing, and the temporal acuity trials took place on the second, sixth and tenth days of testing (see electronic supplementary material Figure S1A). Individuals were given different contrast sensitivity or temporal acuity playbacks on each of their trials.

All videos of the trials were uploaded to the software Loopy (Loopbio, Vienna, Austria www.loopbio.com/loopy/) for analysis. Each visual performance trial (n = 486) was scored manually using the “scoring” function in Loopy: on each frame of the video, the fish was scored as moving in either a clockwise or anticlockwise direction (see electronic supplementary material S2B&C). Once all videos had been manually scored, the behavioural ethogram generated by Loopy was downloaded and imported into MATLAB. The amount of time the fish was oriented in the same direction as the rotating stripes was totalled for each of the 20 different treatments (for both contrast sensitivity and temporal acuity) within each playback. From these values, the proportion of time the fish spent oriented in the same direction as the rotating stripes was calculated (similar response variables have been used in Carvalho et al. 2002, Matsuo et al. 2021, and Bak-Coleman et al. 2015). As there were two repeated values for each stimulus within a playback (i.e., clockwise, and anticlockwise treatments), the total proportion of time a fish spent oriented in the same direction of the stripes was combined for both clockwise and anticlockwise directions, giving ten proportions per individual for each stimulus type. We initially attempted to fit sigmoidal curves to each individual’s responses across the ten contrast or temporal acuity treatment levels. This would have allowed us to estimate the stimulus level at which each fish reached a predefined response criterion (e.g., 75%), providing an individual measure of contrast sensitivity or temporal acuity. However, behavioural responses were highly variable and did not consistently increase or decrease across treatment levels, making it difficult to fit reliable curves and estimate thresholds. Instead, we therefore calculated the average proportion of time each fish swam in the same direction as the rotating stripes across treatment levels within a trial. While this approach does not provide individual perceptual thresholds, it provides an approximation of overall visual performance in the contrast or temporal acuity assays. Individuals with higher visual performance scores (closer to 1) were those that spent more time oriented in the same direction as the stripes across all treatments. We later created an overall visual performance score for contrast sensitivity, and an overall visual performance score for temporal acuity, by averaging the individuals’ three contrast sensitivity or temporal acuity scores separately.

### Exploration assays

Exploration trials were performed in the same experimental set up as the visual performance trials but without the central circular drum (Figure 1B). In this experiment, the same fish tested in the visual performance assays were allowed to freely explore a large circular arena (80 x 29 cm; diameter x height) for 20 minutes. Each fish was tested twice, with trials four days apart. Each trial consisted of fish exploring the arena with backgrounds that varied in spatial frequency for 10 minutes per background. This was done to test whether individuals with higher visual performance scores explored these two types of environments differently to those with relatively poorer visual performance scores. To create the two backgrounds with different spatial frequencies, a greyscale image of a rocky substrate (see electronic supplementary material Figure S2D&E) was projected into the arena at 100% or 200% magnification (see electronic supplementary material Figure S2D&E).

Two playbacks of these backgrounds were created, one in which the high spatial frequency background was presented during the first 10 minutes of the trial followed by the low spatial frequency background, and vice versa. The presentation of the playbacks was balanced across individuals and across the two trials, so that half the individuals received the high or low spatial frequency background first, and half the individuals received either the same or different playback on their second trial.

At the start of each trial, an individual was transferred from its holding tank into the experimental arena where they were left to acclimate for 10 minutes. During this acclimation period, individuals were exposed to a greyscale background projection (RGB: 195,195,195). After the 10-minute acclimation period, there was a 10 second transition period, involving the experimental background stimuli gradually fading in slowly to ensure the fish were not startled. The background stimuli remained for 10 minutes before entering another transitionary phase, with the first background fading out and the next one fading in. Movement parameters were only extracted between 00:10 - 10:00 minutes and 10:10 - 20:00 minutes within each trial to avoid analysing movements during these transitionary periods. At the end of the 20-minute trial, the test individual was removed, placed back into its holding tank and the process was repeated for the next individual until all 12 fish had been tested. The order that the fish were trialled within a day was randomised and different between the two days of testing to eliminate any potential effect of time-of-day effects.

To quantify individuals’ movement characteristics, videos were uploaded into the software Loopy. Using Loopy’s machine learning tracking software, a deep-learning model was created to identify the head of the fish in each video. To do this, a total of 20 exploration videos were first uploaded to Loopy to be manually annotated. For each video, 48 frames were annotated to identify the head of the fish, defined as the position directly between the eyes. Once 20 videos had been annotated, a deep learning “key point detector” model was created in Loopy and trained to identify the location of the head in the images. The trained model was then used to predict the head of the fish across all frames of all trial videos, and tracks were then imported into MATLAB. Each track was visually inspected to check tracking accuracy before data, in the form of x, y coordinates of the fish’s head positions, were imported into MATLAB. If false positives were recorded, the model was retrained to improve accuracy. The *x* and *y* coordinates of the fish’s head were first smoothed with a third order median filter. We then calculated the speed of a fish on each frame by taking the distance travelled between successive frames. Sticklebacks typically swim with a saltatory motion, with periods of movement interspersed with stationary periods, evident in log_10_ distribution of all individuals’ speeds (a bimodal distribution, where either the fish could be defined as moving (travelling > 10 mm s^-1^) or stationary (travelling ≤ 10 mm s^-1^) (Figure 3B). For each fish, we calculated the proportion of time the fish spent stationary, and the median speed of the fish when it was moving as measures of its exploration in both times when the backgrounds spatial frequency was high and low.

### Sociability assays

To measure individual sticklebacks’ sociability, a choice tank (50 x 25 x 20 cm; length x width x height) was placed centrally inside the circular experimental arena (Figure 1). The choice tank comprised of white Perspex exterior and was split into three compartments by two transparent Perspex dividers, creating two smaller end compartments (10 x 25 x 20 cm; length x width x height) flanking a larger central compartment (30 x 25 x 20 cm; length x width x height) (Figure 1C). The tank was filled to a depth of 15 cm with conditioned and aerated water. To ensure adequate aeration throughout the trials, we placed a NICREW 1.7 W air pump with two split aerators at 3 cm depth. After every trial, 3 litres of water were exchanged from the circular tank and the central compartment of the choice tank, to ensure adequate aeration of the water within the tank. The arena was lit from above by projecting an entirely greyscale background (RGB: 195,195,195) into the arena.

The evening before the sociability trials began, four non-breeding sticklebacks (not tested in the experimental trials) of similar size to each other were randomly selected from one of the stock housing tanks and placed inside the circular arena to be acclimated overnight. The following morning, the stimulus fish were initially placed into one of the end compartments of the choice test. For each trial, an individual focal fish was placed into the central compartment of the choice tank and left to acclimate for 10 minutes. At the end of the 10-minute acclimation period, recording of the trials began, and trials were filmed using a Nikon D7000 camera. Trials lasted 20 minutes, and on completion of the trial, the focal fish was removed and placed back into its corresponding holding tank before the next focal fish was used. This was repeated throughout the day until all 12 fish had been tested. Similarly, to previous trials, the order in which the 12 fish were tested was randomised throughout the day. At the end of every third trial, the stimulus fish were moved from one end compartment to the other. The end compartment in which the stimulus fish first started on was randomised between the two sociability trials the focal fish performed. At the end of the day, the stimulus fish were removed and returned to a housing tank. The four stimulus fish were not reused and were never used as experimental fish.

To quantify the sociability of each fish, the videos were uploaded to the software Loopy. Each video was spatially cropped at the end compartments, so that only the central compartment of the choice tank was visible (this meant the observer was blind to which end of the tank the stimulus fish were in). Loopy’s integrated tracking software was used to create a deep learning model to track the head of focal fish. Loopy model parameters were set to the same values as in the exploration trials. When creating the model for the sociability analysis the videos were cropped to only include the central compartment of the choice chamber tank, to ensure only the focal fish was tracked. Each track was visually inspected in Loopy for accuracy before being imported into MATLAB. Using these tracking data, we calculated the proportion of time the fish spent on the same side of the arena as the stimulus shoal and took this as a measure of an individual’s sociability.

### Statistical analysis

We first tested whether there was evidence that fish were more likely to swim in the same direction of the stripes in the visual performance assays compared to random chance. We thus used two one-sample t-tests to ask whether an individual’s mean score (proportion of time oriented in the same direction as the rotating stimuli) differed from a null expectation of 0.5. Next, to test whether individuals showed repeatable differences in their visual performance, we used two two-way intraclass correlation coefficients (ICC) tests using the “irr” package (Gamer et al., 2019). An ICC identifies whether individuals’ contrast sensitivity or temporal acuity scores across trials were repeatable, with an ICC value closer to 1 indicating individuals had strong repeatability. To test if there was a relationship between an individuals’ visual performance scores, we used a linear model (LM) to ask whether an individual’s overall temporal acuity score (mean across three trials for each individual) varied as a function of its overall contrast sensitivity score (mean value across three trials for each individual). We also used two linear models to ask whether variation across an individual’s mean visual performance scores could be explained by an individual’s body size. Two of the temporal acuity treatments had stimulus rotation speeds that were > 150 deg s^-1^. In these two treatments, fish spent less than 50% of their time oriented in the same direction as the stripes (Figure 2B), suggesting that potential aliasing effects were occurring (fish were perceiving the stripes to be moving in the opposite direction to the direction they were projected). We therefore re-ran the above analyses with each individual’s temporal acuity scores calculated without these two treatments. Removing these treatments did not qualitatively alter our findings and we report these new values alongside results with all treatments included.

**Figure 2:**
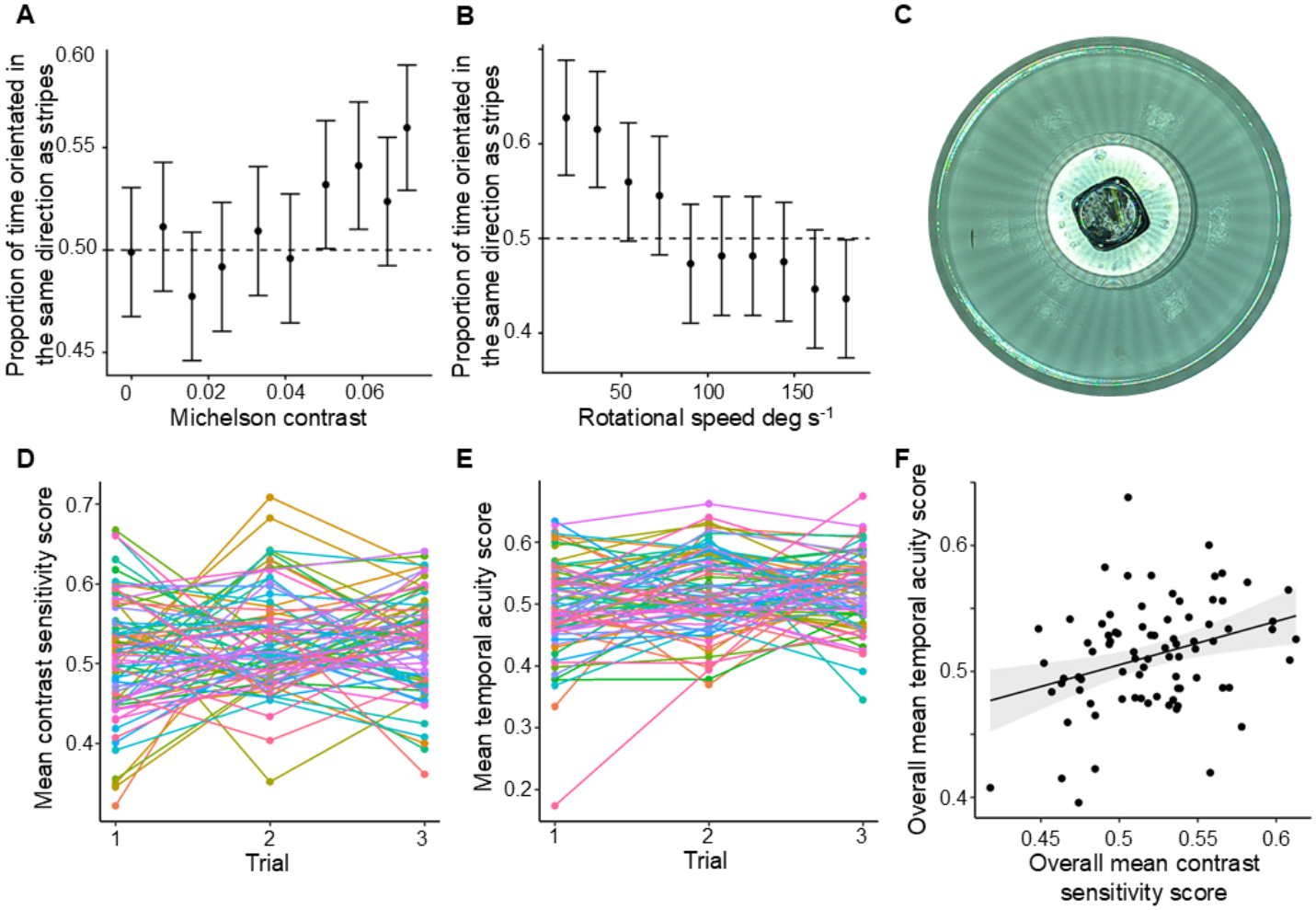
(A & B) Quantification of individuals’ visual performance for contrast sensitivity (A) and temporal acuity (B). Both plots show the proportion of time the fish spent oriented in the same direction of the stripes plotted as a function of the visual treatment. The horizontal dotted line represents the expected proportion of time the fish would spend travelling in the same direction of the stripes if they were not detected. Values above or below this line indicate the fish were on average oriented in the same or different direction as the rotation of the stripes, respectively. Error bars indicate standard error. (C) Top-down view of the optomotor apparatus used to quantify individuals contrast sensitivity and temporal acuity. Mean contrast sensitivity (D) and temporal acuity (E) scores (measured as the proportion of time spent travelling in the same direction as the stripes) for all individuals across their three trials. Each coloured line connects an individual fish’s scores between each of its three trials (n = 81). Stratified lines indicate evidence of consistent individual differences in perceptual scores: individuals were repeatable in their temporal acuity scores across three trials (ICC = 0.15, *p* = 0.011, E) but there was no evidence they were repeatable in their contrast sensitivity scores (ICC = 0.08, *p* = 0.114, D). (F) Relationship between an individual’s mean contrast sensitivity and mean temporal acuity scores (average taken across each of the three trials, LM: F_1_ = 9.22, *p* = 0.003). Points show raw values (one per fish) while the line is based on predicted values from a linear model. Shaded error bars show 95% confidence interval.

To determine if individuals showed consistent individual differences in their exploration behaviours across the two trials (median speed and proportion of time spent stationary within trial), we used two mixed models to ask whether an individual’s behaviour (speed/proportion time stationary) in the second trial varied as a function of its behaviour in the first trial. Because individuals experienced a high and low spatial frequency background during trials, we included an interaction term between spatial frequency (high/low) and an individual’s behaviour (speed or proportion time stationary) in the first trial. This meant there were repeated observations per fish, so we included fish ID as a random effect. Models were run using the “glmmTMB” package (Brooks et al, 2017). A beta family was specified for the mixed model relating to the proportion of time fish spent stationary within each trial, while median speed values were square root transformed to meet linear model normality assumptions. For speed values, we also log transformed the speed values for trial one (included as a model predictor). We also included the fish’s body length as a fixed effect in both models to determine whether body length predicted an individual’s exploratory behaviours.

We then tested for a relationship between individual’s overall visual performance scores and their exploratory behaviour. Because there was a relationship between an individual’s overall contrast sensitivity and temporal acuity scores (Figure 2F) we used four further mixed models to ask whether an individual’s mean proportion of time spent stationary across the two trials (beta family generalised linear mixed model (GLMM)) and an individual’s mean speed across the two trials (log transformed linear mixed model (LMM)) varied as a function of a 1) an individual’s overall contrast sensitivity score and 2) an individual’s overall temporal acuity score. Overall contrast sensitivity or temporal acuity (depending on the model) was included in an interaction term with complexity. Body size was specified as a fixed effect, and fish ID was specified as a random effect in all four models. For all models, non-significant interaction terms were dropped (if p > 0.05, determined using likelihood ratio tests) as we were interested in a main effect of overall contrast sensitivity and temporal acuity in predicting an individual’s exploratory behaviours.

To test whether individuals showed consistent differences in these sociability scores we used a linear model which tested whether individuals’ sociability scores from their first trial predicted their sociability scores from their second trial. These data were highly skewed: 72% of trials involved the fish spending more than 90% of the time with the stimulus shoal. To meet model normality assumptions, we thus transformed both the sociability scores for each fish using an “ordernorm” transformation from the “bestNormalize” package (Peterson, 2021). This transformation ranks the data and assigns a value to each data point taken from a normal distribution. We used a further linear model to ask whether individuals’ body size was related to their mean sociability scores across their two trials. Mean sociability scores were also ordernorm transformed to meet normality assumptions. Finally, we used another two linear models to ask whether an individual’s mean sociability scores across their two trials (ordernorm transformed) varied as a function of 1) their overall contrast sensitivity score and 2) their overall temporal acuity score. All models and analyses were conducted in R version 4.0.2 (R Core Team 2020). We checked model assumptions (e.g., normality, residual distributions) using the “performance” (Lüdecke et al, 2021) and “DHARMa” packages (Hartig, 2022). For each model we also checked for the presence of outliers: if outliers were detected and had a significant effect on the result (e.g., changed result from significant to non-significant, and vice-versa), we report p values with and without outliers. We used the package “bestNormalize” (Peterson, 2021) to identify the most appropriate transformations for model response variables. For all models, the significance of fixed effects was assessed by comparing models with and without the effect of interest using likelihood ratio tests (“drop1” function). Goodness of fit was assessed using the final model’s R^2^ values. Figures were produced with the “ggplot2” function (Wickham 2016) and using the base plots in MATLAB.

## RESULTS

### Testing for repeatable differences in individuals’ visual performance

In the contrast sensitivity assays, the proportion of time fish spent oriented in the same direction as the stripes increased above a null expectation (0.5) as the contrast differences between the bands increased (Figure 2A). In the temporal acuity assays, the proportion of time fish spent oriented in the same direction as the stripes decreased to a null expectation (0.5) as the rotational speed of the bands increased (Figure 2B). Across all contrast differences or rotational speeds, fish spent a greater mean proportion of time travelling in the same direction of the bands than not (contrast sensitivity assays; one sample t-test: t_80_ = 4.64, *p* < 0.001; temporal acuity assays: one sample t-test: t_80_ = 2.58, *p* = 0.012, without including trials with rotational speeds > 150 deg s^-1^: t_80_ = 4.07, *p <* 0.001). While we found no evidence that individuals showed consistent repeatability in their mean contrast sensitivity scores across their three contrast sensitivity trials (ICC = 0.08, *p* = 0.114; Figure 2D), individuals did show repeatable differences in their temporal acuity scores across their three trials (ICC = 0.15, *p* = 0.011; Figure 2E, without including trials with rotational speeds > 150 deg s^-1^: ICC = 0.19, *p* = 0.003). We calculated a measure of a fish’s overall contrast sensitivity score (the mean of their contrast sensitivity scores across all their three trials) and an overall measure of a fish’s temporal acuity score (individuals’ mean temporal acuity score over all their three trials). There was a positive relationship between individuals’ overall contrast sensitivity and overall temporal acuity scores (LM: F_1_ = 9.22, *p* = 0.003, R^2^ = 0.10; Figure 1F, without including trials with rotational speeds > 150 deg s^-1^: F_1_ = 8.91, *p* = 0.004): individuals with relatively higher contrast sensitivity scores were also able to respond to faster rotational speeds suggesting higher temporal acuity. We therefore used an individual’s mean value across these two overall scores as a measure of each individual’s overall ‘visual performance’ (Figure 2F). Body size did not explain variation across individuals in their mean contrast sensitivity scores nor their mean temporal acuity scores (LMs: both *p >* 0.05; Supplementary Table S1).

### Testing for relationships between individuals’ visual performance and movement characteristics during exploration

Individuals were consistent in the amount of time they spent stationary between their two exploration trials (beta GLMM:χ^2^_1_ = 32.41, *p* < 0.001, marginal R^2^ = 0.42; Figure 3C): individuals that spent more time stationary in their first exploration trial also spent more time stationary in their second exploration trial. Individuals also showed repeatability in their speed when moving between their first and their second exploration trial (LMM:χ^2^_1_ = 55.81, *p* < 0.001, marginal R^2^ = 0.48; Figure 3D): individuals that were faster in their first exploration trial were also faster in their second exploration trial. There was no evidence that the proportion of time an individual spent stationary, or its speed, depended on the size of the fish (beta GLMM/LMM: both *p* > 0.05; Supplementary Table S1) or that fish changed their behaviour across trials in high versus low spatial frequency backgrounds (beta GLMM/LMM: non-significant interaction terms, *p* > 0.05; Supplementary Table S1).

**Figure 3:**
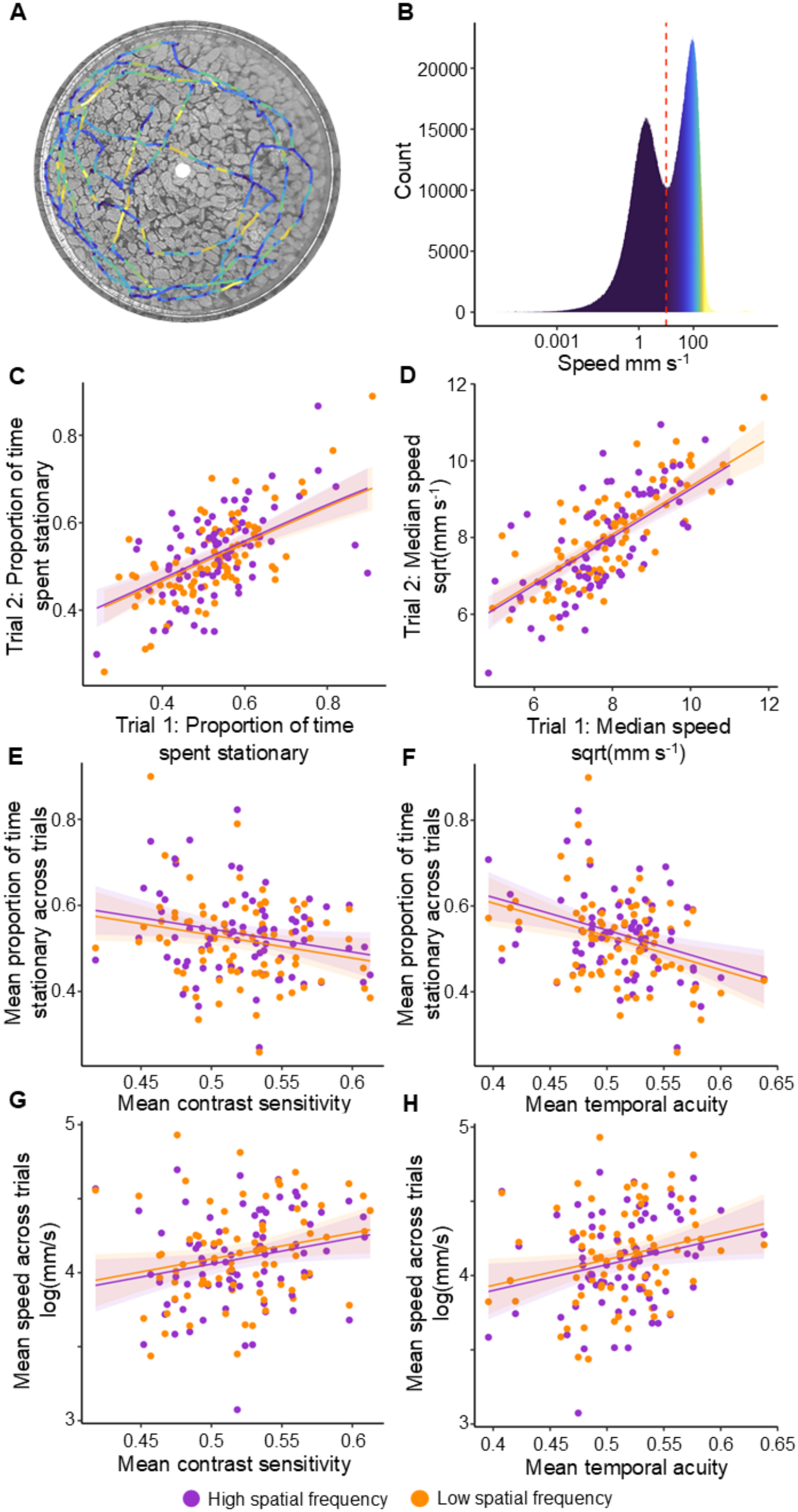
(A) Example speeds and movement patterns of an individual fish during an exploration trial. Trial background shows a high spatial frequency background. The colours of pathways in A relate to x axis scale in the histogram illustrating the frequency of speed values from all individuals throughout the exploration trials (B). The vertical red line indicates the cut off at 10 mm s^-1^ where values to the left were categorised as an individual being stationary, and values to the right indicated as an individual moving. Speeds are log transformed. (C & D) The relationships between the proportion of time individuals spent stationary (C) and median speed while moving (d) in the fish’s first and second trials (proportion stationary, beta GLMM: χ^2^_1_ = 32.42, *p* < 0.001, speed, LMM: χ^2^_1_ = 55.81, *p* < 0.001). Trials were conducted across two background images showing a high (purple points) and low (orange points) spatial frequency backgrounds. (E & F) The relationships between individuals’ visual performance scores and their exploration behaviours. (E/F) The relationship between an individuals’ contrast sensitivity (E) and temporal acuity (F) scores versus the proportion of time an individual spends stationary in the exploration trial (contrast sensitivity beta GLMM: χ^2^_1_ = 3.95, *p* = 0.047, *p =* 0.065 with two outliers removed; temporal acuity beta GLMM: χ^2^_1_ = 9.93, *p* = 0.002). (G/H) The relationship between individuals’ contrast sensitivity (G) and temporal acuity (H) versus their mean speed in the exploration trials (contrast sensitivity LMM: χ^2^_1_ = 4.54, *p* = 0.033, temporal acuity LMM: χ^2^_1_ = 5.00, *p* = 0.025). For subplots (C - H), points show raw values while lines are based on predicted values from a beta GLMM (C, E, F) and linear mixed model (D, G, H). Shaded error bars represent 95% confidence intervals from mixed model predictions.

Individuals with higher overall contrast sensitivity and/or temporal acuity scores spent less time stationary while exploring (contrast sensitivity beta GLMM:χ^2^_1_ = 3.95, *p* = 0.047, marginal R^2^ = 0.04, *p* = 0.065 with two outliers removed; Figure 3E, temporal acuity beta GLMM:χ^2^_1_ = 9.93, *p* = 0.002, marginal R^2^ = 0.10; Figure 3F) and explored their environment at faster speeds (contrast sensitivity LMM:χ^2^_1_ = 4.54, *p* = 0.033, marginal R^2^ = 0.06; Figure 3G, temporal acuity LMM:χ^2^_1_ = 5.00, *p* = 0.025, marginal R^2^ = 0.06; Figure 3H). Fish spent more time stationary, on average, in high spatial frequency backgrounds compared to low spatial frequency backgrounds (both beta GLMMs, β = −0.06,χ^2^_1_ = 4.19 or 4.21, *p* = 0.040 or 0.041; Figure 3E,F; Supplementary Table S1) and swam at faster speeds in low spatial frequency backgrounds compared to high spatial frequency backgrounds (both LMMs, β = 0.03,χ^2^_1_ = 4.52, *p* = 0.033; Figure 3G,H; Supplementary Table S1). However, despite these differences for spatial frequency, there was no evidence that background spatial frequency modified the relationships between contrast sensitivity, temporal acuity and exploratory behaviours (beta GLMMs/LMMs: non-significant interaction terms, *p* > 0.05; Figure 3E, F,G,H; Supplementary Table S1).

### Testing for relationships between individuals’ visual performance and their sociability

Individuals were consistent in their sociability between their first and second social assay (LM: F_1_= 71.87, *p* < 0.001, R^2^ = 0.48; Figure 4B): individuals that spent a higher proportion of time with conspecifics in their first trial spent a higher proportion of time with conspecifics in their second trial. There was no evidence that an individuals’ contrast sensitivity or temporal acuity scores were related to their sociability (contrast sensitivity LM: F_1_ = 0.45, *p* = 0.504; Figure 4C, temporal acuity LM: F_1_ = 0.10, *p* = 0.755; Figure 4D). There was also no evidence that body size influenced the mean proportion of time individuals spent associating with conspecifics (LM: *p* > 0.05; Supplementary Table S1).

**Figure 4:**
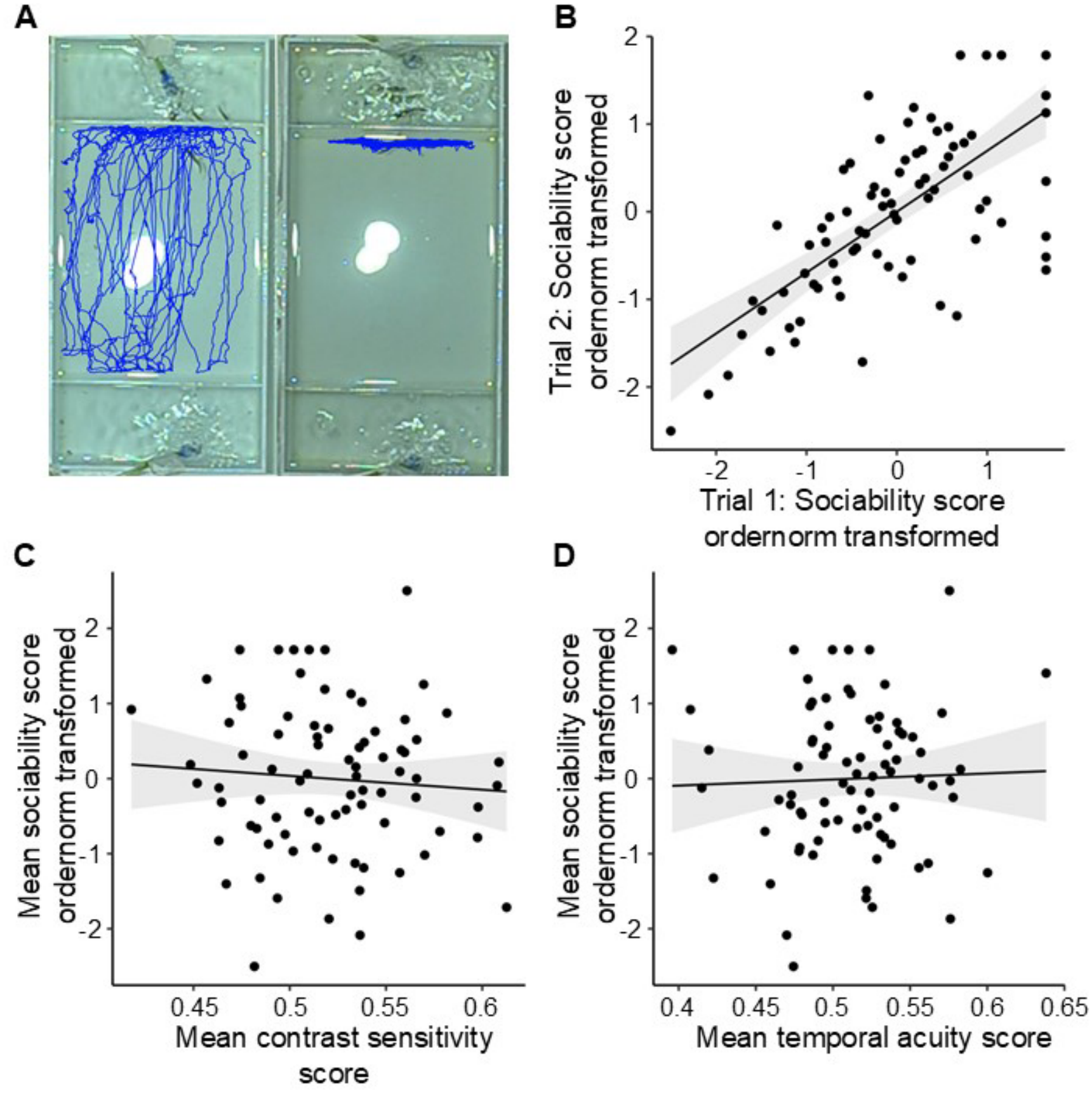
(A) Tracks (generated with the software, Loopy, Loopbio) from individual fish showing an example of a fish with a low sociability score (left) and another fish with a high sociability score (right). Sociability scores were calculated from the proportion of time each fish spent shoaling with conspecifics. (B) The relationship between the sociability scores of individuals in their first versus their second trial (LM: F_1_ = 71.87, *p* < 0.001). (C/D) The non-significant relationships between an individual’s contrast sensitivity (C) or temporal acuity (D) scores and its sociability score (contrast sensitivity LM: F_1_ = 0.45, *p* = 0.504; temporal acuity LM: F_1_ = 0.10, *p* = 0.755). (B, C & D) Points show raw values (one per fish) while lines are based on predicted values from a linear model. Shaded areas show 95% confidence intervals from model predictions. Due to high skew, data were ordernorm transformed to meet model assumptions.

## DISCUSSION

Individual sticklebacks showed repeatable differences in their visual performance scores, and these differences predicted levels of exploration behaviour but not sociability. These relationships suggest links between visual performance and animal movement, and more generally demonstrates a potential mechanistic link between visual information acquisition and individual differences in behaviour.

We identified repeatable differences in individuals’ temporal acuity scores, but not contrast sensitivity scores, although individuals’ mean contrast sensitivity scores were related to their mean temporal acuity scores. In visual systems, overall visual performance, in terms of spatial and temporal acuity and contrast sensitivity can only be improved as a whole by increasing eye size (Land & Nilsson, 2012), with larger eyes generally able to capture more light and pack in more photoreceptive units (Lee, 1980). Eye size scales with body size in fishes (Caves et al, 2017), and so individuals with larger body sizes (and hence larger eye sizes) are predicted to have improved visual performance than smaller individuals (Groegner et al, 2005; Kiltie, 2001) owing to increased light capture and/or numbers of photoreceptors (Cronin, Johnsen & Marshall, 2014). However, individual aspects of visual performance can be traded off against others. For example, fruit fly (*Drosophila melanogaster*) with nutritionally induced small eyes can maintain levels of contrast sensitivity similar to average eye-size flies by temporally summing visual input, thereby reducing temporal acuity (Currea, Smith & Theobald, 2018). In our study, there was no effect of body size on visual performance scores despite some individuals being half the size of others, and despite such size-performance relationships being found in other fish (*Poecilia reticulata, Pleuronectes platessa* and *Scophthalmus maximus*) (Neave, 1984; Corral-López et al, 2017). One factor which may explain this result could be that the only aspect of visual performance that may be scaling with size in this context is spatial resolution (which we did not directly measure). Here, fish with larger eyes may be benefitting from higher spatial acuity while maintaining temporal acuity and contrast sensitivity at the same level as conspecifics with smaller eyes. Given that large and small fish likely inhabit similar high light environments where visual sensitivity is less of a limiting factor, it seems likely that the largest benefit from having large eyes would be from an increased spatial acuity.

Individual differences in visual performance were linked to individual differences in exploration. In particular, individuals with higher visual performance spent less time stationary when exploring. Movement induces self-induced (egocentric) motion blur in individuals’ visual fields (Schweitzer & Rolfs, 2020), which can reduce the ability to detect visual information (Anderson et al., 1997). Therefore, spending more time stationary could increase the opportunity to detect allocentric predator or prey movement viewed against stationary backgrounds (Anderson et al., 1997; Langerhans, 2009). Individuals with higher visual performance, however, may be able to reduce the time spent stationary, as information could be more rapidly accumulated during these stationary periods or acquired over greater distances. An increase in temporal acuity is likely to decrease the effect of motion blur on visual systems (Lee, 1980; Kubo et al, 2014), and this could lead to individuals with higher visual performance being able to travel relatively quicker while on the move. Therefore, individuals may modulate their movement profiles to improve information detection given the performance of their visual systems. On the other hand, while improved visual performance allows individuals to extract visual features from their environment in more detail (Caves et al, 2018), the energetic costs associated with maintaining and repairing these sensory systems may result in a trade-off with the energetics of motion. In particular, increased energetic requirements may be offset by reductions to the energy expenditure that might be needed to slow down and stop moving while exploring (Kramer and McLaughlin, 2001; Langerhans, 2009). In these fishes, like many others, stopping often involves active braking, with individuals extending their pectoral fins to slow down, which can be particularly energetically costly (Blake, 1983; Kramer and McLaughlin, 2001). Therefore, individuals with higher visual performance may alleviate these costs by slowing down less often, thereby improving their travelling efficiency. Overall, the causal link between increased exploration and improved visual performance requires experimentally testing.

The relationship between exploration and visual performance could also be affected by our methodology for measuring visual performance. Despite optomotor assays being a useful non-invasive method of testing visual performance, they require a degree of motivation (Shaw & Tucker, 1965). Individuals that tend to consistently move at relatively faster speeds when exploring the arena, may have also been visually ‘caught’ by the optic flow stimulus. In particular, in the case of the temporal acuity stimuli, a stationary animal may never respond to an optic-flow stimulus if that stimulus is above its threshold for detection. However, if an animal travels in the same direction as the stimulus, the relative speed of the optic flow (calculated as the stimulus speed minus the fish’s speed) decreases, potentially bringing the stimulus below the animal’s threshold for detection. Consequently, individuals that tend to move faster might appear to have higher temporal acuity simply because their movement occasionally aligns them with the motion of the visual pattern. This highlights the importance of accounting for motion-stimulus interactions in studies of visual performance and future studies could test for this with optokinetic tests, where reflexive eye, instead of whole-body movements are used as a proxy for visual performance (Mueller & Neuhauss, 2010).

We expected individuals with increased sociability scores to have reduced visual performance scores, as these individuals may be less likely to detect threats and therefore rely more on grouping to mitigate this risk. However, there was no relationship between individuals’ sociability and their overall visual performance, despite finding repeatable differences in individuals’ sociability. Previous studies have detected no relationship between individuals’ sociability and exploratory behaviour in sticklebacks (Jolles et al. 2017, Bevan et al. 2018), and given we found visual performance was linked with exploration but not sociability, our results are consistent with this finding. The majority of fish in our study spent a large proportion of time shoaling with conspecifics, highlighting that regardless of visual performance, individuals are likely to associate with conspecifics. Whether individuals’ visual performance is related to social information use, however, is more difficult to assess. Here, the proportion of time spent associating with conspecifics has been suggested to be a good proxy for an individual’s social attraction to others, but less useful to assess social information use (Sumpter et al, 2008, Webster & Laland, 2015). Instead, it has been suggested that other behavioural metrics, such as the tendency of individuals to align with other group members while on the move, may be more indicative of social information use (Sumpter et al. 2018, MacGregor et al, 2020). Moving forward, it would be useful to use other metrics of an individuals’ reliance on social information, such as the tendency for individuals to align with group mates or the spatial positions they adopt in moving groups, and test if these measures are related to individual differences in visual performance.

Together, this study has investigated links between differences in individuals’ visual performance and their exploratory and social behaviour. Future studies to investigate the causal links between behavioural differences and visual performance and test the functional consequences of these relationships.

## Supporting information

R code for manuscript

README

Manuscript data

## ACKNOWLEDGMENTS

This work was supported by the Whitten Programme in Aquatic Biology, a Swedish Research Council grant (2018-04076), and the Office of Naval Research Global (N62909-21-1-2005). K.D. was funded by Christ’s College Charles Darwin and Galapagos Islands Trust Fund.

