## Supplementary material for "Proxies for visual performance predict repeatable individual differences in exploratory but not social behaviours"

Electronic Supplementary Material for:


### Data availability:

All data used in this manuscript can be found on Dryad via the link below.

https://datadryad.org/stash/share/kBXPggiAlsG0dhzvS8bYvCBeHVJGL6i9TCEk0Fe1lEY

### Supplementary Methods:

**Supplementary Figures:**

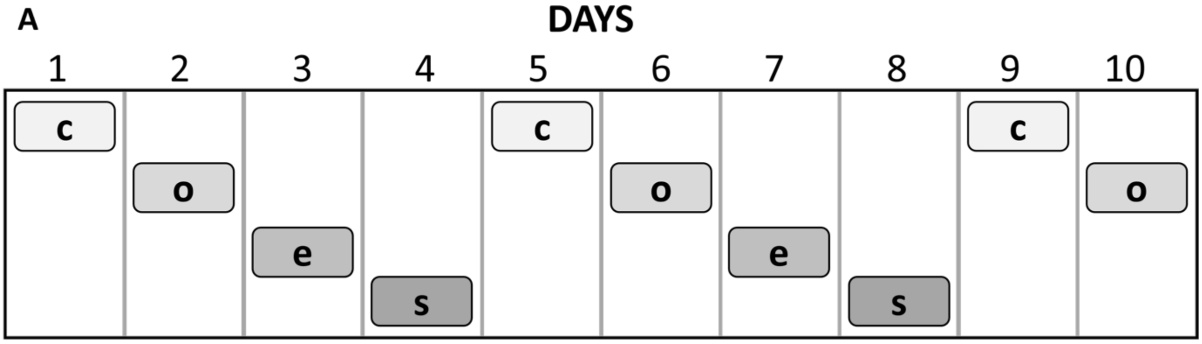


**Figure S1: (A) Infographic depicting the experiment structure across a ten-day testing period, where each letter represents the assay completed that day. Each fish (n = 81) underwent all ten days of assays (except n = 3 individuals that did not complete all trials). Visual performance was investigated using two metrics contrast sensitivity (c) and visual acuity (a). Both contrast and acuity trials appeared three times throughout the ten-day period. Exploration (e) was tested twice and always followed the acuity test. Sociability (s) was investigated using two sociability choice assays following the exploration trials. All sets of trials were completed in the same order and only individuals that completed the full ten days were involved in subsequent analyses. (B, C and D)**

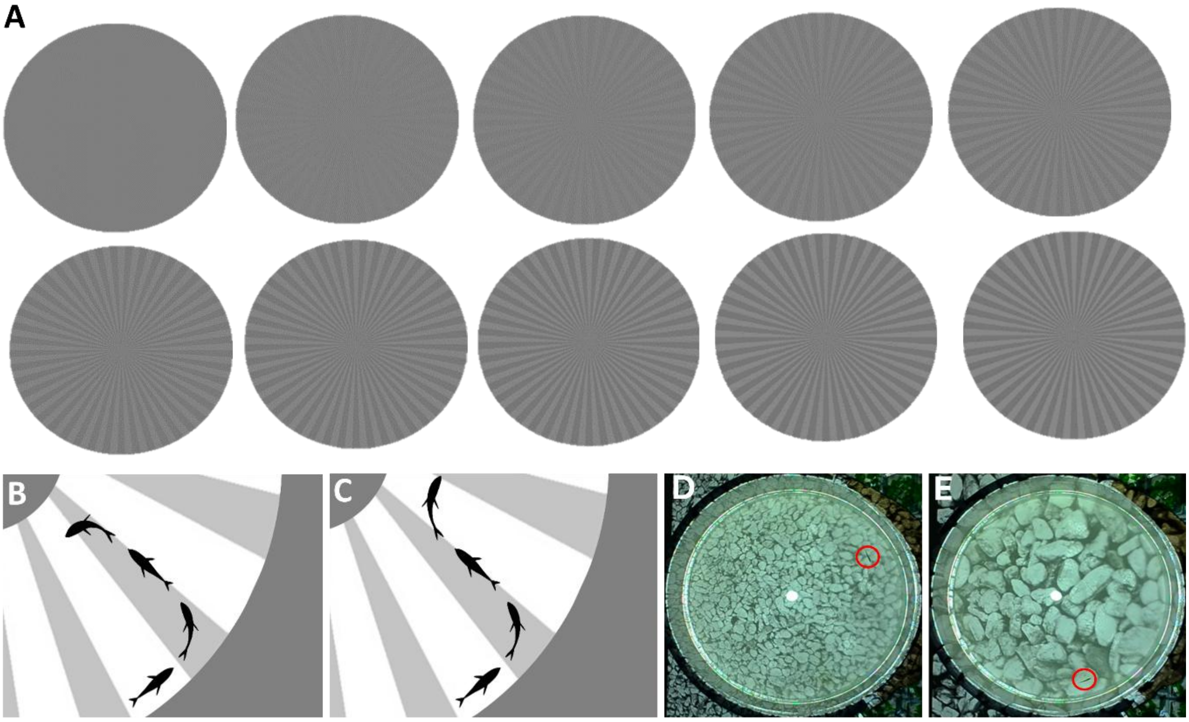


**Figure S2: (A) Images of the contrast treatments used in the contrast sensitivity assays. From top left to right along row one and then row two, shows increasing contrast stimuli used in the contrast sensitivity trials starting from 128:128 RGG (top left) to 119:137 RGB (bottom right). (B and C)**

**Schematics of criteria to determine directionality of an individual. (B) If an individual, initially was oriented in one direction, moved perpendicular to the incoming stimuli before fully changing direction, it was classified as orienting in the opposite direction to previous movements as soon as it had turned beyond 90˚ from its original bearing. Individuals observed moving backwards were classified as oriented in the direction they were facing. (C) If an individual was initially oriented in one direction, began moving perpendicular to the stimuli but then oriented in its original direction, it was classified to have been oriented in the same direction throughout this manoeuvre. (D and E) Video stills from the exploration assays. An image of rocks without manipulation comprised the high spatial frequency background treatment (D), while the same image magnified 100% comprised the lower spatial frequency treatment (E). Fish located inside red circle.**

To ensure the backgrounds used in the exploration experiment were of similar contrast we obtained local Michelson contrast values within the experimental arena. To do so 32 equidistant points were sampled for reflectance values using a spectrometer (Ocean HDX) coupled to a 600 μm bare optic fibre (P600-10-UV/VIS; both Ocean Insight, Orlando, USA). We mounted the uncoupled end of the optic fibre at a 45 degrees angle approximately 10 cm above each point. We then calculated Michelson contrast between adjacent neighbouring points (Figure S3C) for each background treatment used, grey, low spatial frequency and high spatial frequency.

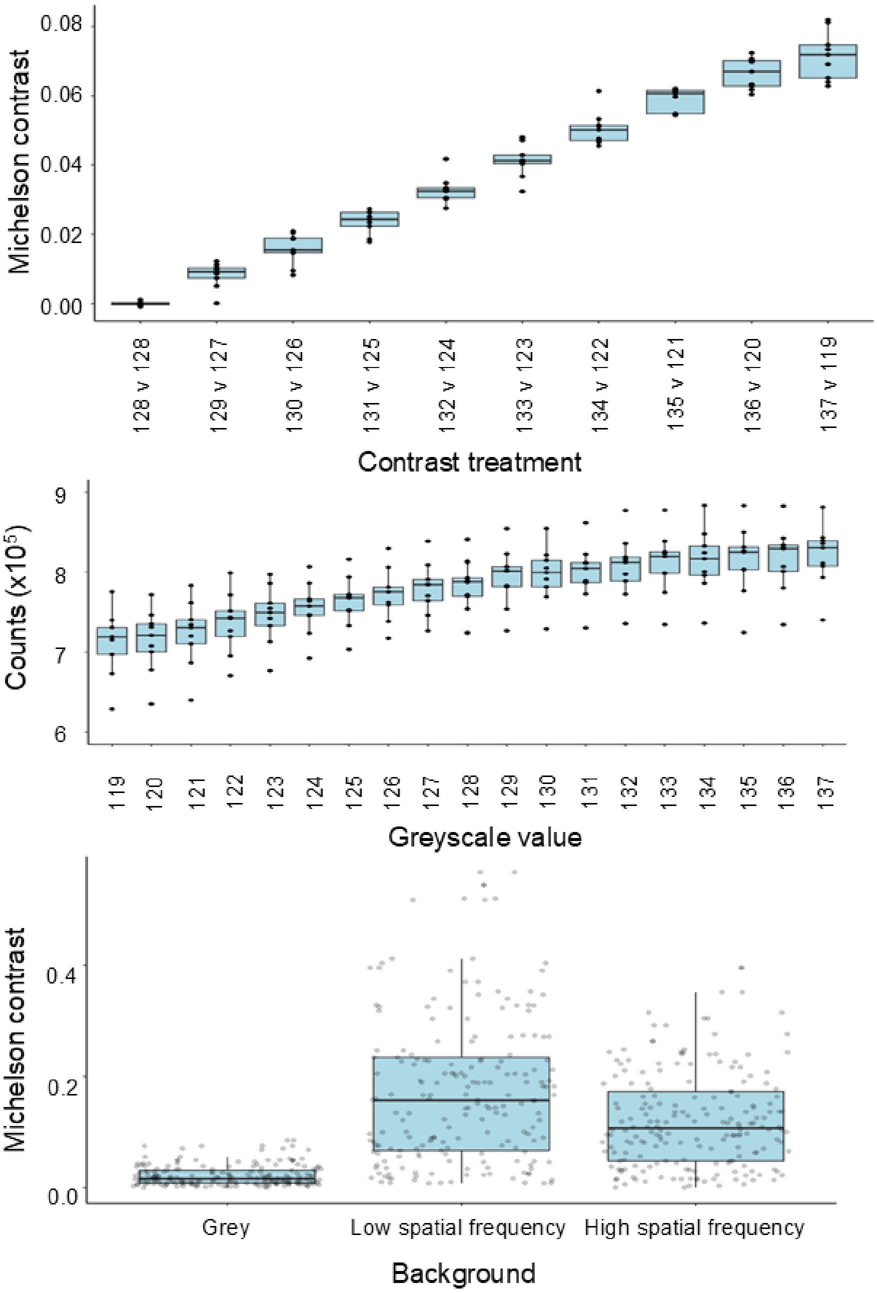


**Figure S3: (A) Michelson contrast values between adjacent segment pairs based on the segment’s reflectance values used in the contrast sensitivity trials. (B) Average reflectance count for each greyscale treatment used in the contrast sensitivity trials. (C) Local Michelson contrast values obtained from 32 allocated points throughout the experimental arena for grey, low spatial frequency and high spatial frequency backgrounds.**

**Table S1: Supplementary table containing statistics for all models used. Where appropriate, response variables were transformed to meet model residual normality assumptions. $\beta$ values show unstandardised effect sizes. $\beta$ values for categorical effect “Spatial frequency” compares low spatial frequency values to high spatial frequency values. Non-significant interaction terms were dropped from final models. Fish ID was specified as a random effect in GLMMs.**

| Model | Type | Response variable | Effect | $\beta$ | Test statistic | DF | $p$ | Fig. |
|---|---|---|---|---|---|---|---|---|
| 1 | LM | Overall mean temporal acuity score | Overall mean contrast sensitivity score | **0.35** | **F = 9.22** | **1** | **0.003** | 2F |
| 2 | LM | Overall mean contrast sensitivity score | Fish total length | 0.00 | F < 0.01 | 1 | 0.948 | - |
| 3 | LM | Overall mean temporal acuity score | Fish total length | 0.00 | F = 1.59 | 1 | 0.211 | - |
| 4 | Beta GLMM | Trial 2: Proportion of time spent stationary | Trial 1: Proportion of time spent stationary | **1.73** | $\mathbf{X^2 = 32.42}$ | **1** | **< 0.001** | 3C |
| | | | Background Spatial frequency | -0.02 | $X^2 = 0.36$ | 1 | 0.546 | |
| | | | Trial 1 stationary * Spatial frequency | 0.34 | $X^2 = 1.12$ | 1 | 0.290 | |
| 5 | LMM | Trial 2: Median speed (square root transformed) | Trial 1: Median speed (square root transformed) | **0.62** | $\mathbf{X^2 = 55.81}$ | **1** | **< 0.001** | 3D |
| | | | Background spatial frequency | 0.07 | $X^2 = 0.63$ | 1 | 0.428 | |
| | | | Trial 1 speed * Spatial frequency | -0.04 | $X^2 = 0.34$ | 1 | 0.560 | |
| 6a | Beta GLMM | Mean proportion of time stationary across trials | Contrast sensitivity | **-2.14** | $\mathbf{X^2 = 3.95}$ | **1** | **0.047**[1] | 3E |

| | | | | | | | | |
|---|---|---|---|---|---|---|---|---|
| | | | Background spatial frequency | **-0.06** | **$X^2$ = 4.21** | **1** | **0.040**[2] | |
| | | | Fish total length | -0.00 | $X^2$ = 0.16 | 1 | 0.687 | |
| | | | Visual performance * Spatial frequency | -0.77 | $X^2$ = 1.33 | 1 | 0.248 | |
| 6b | Beta GLMM | Mean proportion of time stationary across trials | Temporal acuity | **-3.15** | **$X^2$ = 9.93** | **1** | **0.002** | 3F |
| | | | Background Spatial frequency | **-0.06** | **$X^2$ = 4.19** | **1** | **0.041** | |
| | | | Fish total length | -0.00 | $X^2$ = 0.00 | 1 | 0.979 | |
| | | | Visual performance * Spatial frequency | -0.59 | $X^2$ = 0.87 | 1 | 0.351 | |
| 7a | LMM | Mean speed across trials (log transformed) | Contrast sensitivity | **1.75** | **$X^2$ = 4.54** | **1** | **0.033** | 3G |
| | | | Background spatial frequency | 0.03 | **$X^2$ = 4.52** | 1 | **0.033** | |
| | | | Fish total length | -0.00 | $X^2$ = 0.01 | 1 | 0.920 | |
| | | | Visual performance *Spatial frequency | -0.05 | $X^2$ = 0.02 | 1 | 0.896 | |
| 7b | LMM | Mean speed across trials (log transformed) | Temporal acuity | **1.74** | **$X^2$ = 5.00** | **1** | **0.025** | 3H |
| | | | Background spatial frequency | **0.03** | **$X^2$ = 4.52** | **1** | **0.033** | |
| | | | Fish total length | -0.00 | $X^2$ = 0.16 | 1 | 0.687 | |
| | | | Visual performance * Spatial frequency | -0.19 | $X^2$ = 0.26 | 1 | 0.607 | |
| 8 | LM | Trial 2: Sociability score (ordernorm transformed) | Trial 1: Sociability score (ordernorm transformed) | **0.70** | **F = 71.87** | **1** | **< 0.001** | 4B |
| 9 | LM | Mean sociability score | Fish total length | 0.01 | F = 0.38 | 1 | 0.541 | - |

| | | | | | | | | |
|---|---|---|---|---|---|---|---|---|
| | | (ordernorm transformed) | | | | | | |
| 10a | LM | Mean sociability score (ordernorm transformed) | Contrast sensitivity | -1.84 | F = 0.45 | 1 | 0.504 | 4C |
| 10b | LM | Mean sociability score (ordernorm transformed) | Temporal acuity | 0.81 | F = 0.10 | 1 | 0.755 | 4D |

[1] $p = 0.065$ with two outliers removed

[2] $p = 0.015$ with two outliers removed
