## Supplementary material for "Proxies for visual performance predict repeatable individual differences in exploratory but not social behaviours": README

TITLE: Proxies for visual performance predict repeatable individual differences in exploratory but not social behaviours

Description of the data and file structure
The tables below are descriptions of all the .csv data files used in this manuscript. Every metric has been described within each .csv file which can be found within the metafile, Revised_2024_Data_Visual_performance_explains_repeatable_individual_differences.xlsx. 

The code to generate the figures and results for this manuscript can be found in Revised_2024_RCode_Visual_performance_explains_repeatable_individual_differences_v2.R

Data_individual_data.csv
Fish_ID	Individual fish identification number ranging from 1-84
Trial	Trial number e.g. T1, T2 or T3
Contrast	Mean contrast sensitivity score across all three trials per fish
Acuity	Mean visual acuity score across all three trials per fish

Data_body_size.csv
Fish_ID	Individual fish identification number ranging from 1-84
Fish_total_length_mm	Total fish length in mm (from nose to end of tail). Length measured using in ImageJ against a standardised known measurement (ruler)

Data_acuity_plot.csv
Rotational_speed	Speed of rotating stimulus in degree per second, increasing in increments of 18 to create 10 playback treatments
Avpropwith	Mean proportion of time all individuals spent swimming in the same direction as the rotating acuity stimulus
Stderr	Standard error of mean proportion of time all individuals spent swimming in the same direction as the rotating stimulus

Data_contrast_plot.csv
Michaelson_contrast	The Michelson contrast for each grayscale intensity combinations was calculated as Max_grayscale - Min_grayscale / (Max_grayscale + Min_grayscale), giving a value between 0 and 1
Avpropwith	Mean proportion of time all individuals spent swimming in the same direction as the rotating contrast stimulus
stderr	Standard error of mean proportion of time all individuals spent swimming in the same direction as the rotating stimulus

Data_speed_exploration.csv
Fish_ID	Individual fish identification number ranging from 1-84
Complexity	Background complexity of exploration arena, High vs Low
Speed	Median speed of an individual swimming fish throughout exploration trial
PropStat	Mean time an individual spent stationary throughout exploration trial
ntimes_stationary	Number of times each individual was recorded as being stationary for the duration of the trial
ntracks	Number of frames that the fish was present and tracked for within a trial

Data_sociability.csv
Fish_ID	Individual fish identification number ranging from 1-84
Sociability_1	Proportion of time an individual fish spent on the same side of the arena as the stimulus shoal in trial one
Sociability_2	Proportion of time an individual fish spent on the same side of the arena as the stimulus shoal in trial two
Fish_total_length_mm	Total fish length in mm (from nose to end of tail). Length measured using in ImageJ against a standardised known measurement (ruler)

Data_allspeed.csv
Speeds at individual time points across all videos. Data used to create all speed histogram plot.

Data_no_fast_speeds.csv
Fish_ID	Individual fish identification number ranging from 1-84
Trial	Trial number e.g. T1, T2 or T3
Contrast	Mean contrast sensitivity score across all three trials per fish
Acuity	Mean visual acuity score across all three trials per fish


Sharing/Access information
Data are available with this manuscript submission.
